# fastmixture2: Scalable genetic ancestry estimation for biobank-scale cohorts *and beyond*

**DOI:** 10.64898/2026.11.30.770199

**Authors:** Lisa Thunegard, Jonas Meisner

## Abstract

Genetic ancestry estimation is widely used to characterize population structure, but growing sample sizes and genomic coverage make analyses computationally demanding. Here, we introduce `fastmixture2`, a scalable framework for unsupervised ancestry estimation on CPUs and GPUs. The method combines randomized singular value decomposition and alternating least squares initialization with subset refinement and accelerated optimization of the standard admixture likelihood. Memory-mapped genotype access, blockwise CPU processing, and GPU streaming enable out-of-core analysis of datasets larger than system RAM or device memory, extending inference to resource-constrained cloud environments. In 1000 Genomes Project and HAPNEST benchmarks, `fastmixture2` achieved competitive log-likelihoods with much lower runtimes than other evaluated methods. With one million SNPs, it was the only tested method to analyze 1,008,000 individuals on both CPU and GPU within practical computational limits, with mean runtimes below five hours. Previous All of Us studies estimated ancestry proportions using reference-based methods. We jointly estimated ancestry proportions and ancestral allele frequencies across 465,702 participants from one million SNPs, without predefined reference populations, in less than two hours. Together, these advances provide an efficient and flexible framework for unsupervised genome-wide ancestry estimation in the biobanks of tomorrow.

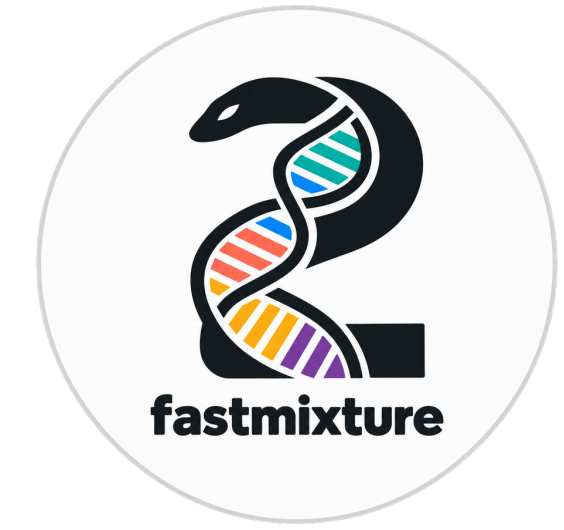

## Introduction

Human genetic variation is strongly correlated with geographic origin, reflecting the demographic history of populations across the globe [1, 2]. In the context of genetic association studies, this population structure presents a fundamental challenge, as failure to account for it can introduce confounding that leads to spurious associations and failures to detect genuine effects [3, 1]. This challenge becomes even more critical as large-scale biobanks continue to grow [4, 5, 6, 7]. One approach to accounting for population structure is unsupervised ancestry estimation, where ancestry proportions are inferred directly from the genotype data [8, 9].

Existing methods differ in their assumptions but can all be understood within the same matrix factorization framework, approximating the observed genotype matrix by lower-rank matrices under different assumptions and constraints [10]. Likelihood-based methods constrain this decomposition under a probability model, using Markov chain Monte Carlo sampling as in `STRUCTURE` [9] or sequential quadratic programming (SQP) as in `ADMIXTURE` [8], achieving high statistical accuracy but at the cost of scalability. Likelihood-free methods instead minimize the squared differences between observed and predicted genotypes, often using alternating least squares (ALS) [11, 12], improving scalability but at the cost of accuracy [10, 13]. Recent efforts to scale likelihood-based inference to biobank data include `fastmixture` [10], which combines ALS-based initialization with mini-batch expectation-maximization (EM), and `ADAMIXTURE` [14], which integrates adaptive moment estimation with EM and offers both CPU and GPU implementations. Despite these advances, ancestry estimation at biobank scale remains computationally challenging.

Here we introduce `fastmixture2`, an extension of the initial version designed for biobank-scale data. `fastmixture2` preserves the standard admixture likelihood objective but changes how it is maximized. For unsupervised fits, it estimates broad population structure from a low-rank approximation, improves the initial estimates through subset refinement, and completes full-data optimization using accelerated SQP updates. Approximate calculations generate candidate updates, which are evaluated using the log-likelihood while enforcing the parameter constraints. This approach reduces computation while retaining the standard admixture likelihood as the final objective. On the 1000 Genomes Project (1KGP) dataset, these advances enable `fastmixture2` to run 13.7× faster on CPU and 6.5× faster on GPU than the recently proposed `ADAMIXTURE` software (v1.8.8), while achieving competitive log-likelihoods. These computational improvements make likelihood-based ancestry estimation feasible at biobank scale.

## Implementation

For *N* individuals, *M* diallelic SNPs, and *K* ancestral sources, we model the allele-count matrix **G** ∈ {0, 1, 2}^*N*×*M*^ as **G** ≈ 2**QP**^*T*^, where **Q** ∈ [0, 1]^*N*×*K*^ contains ancestry proportions with rows summing to one, and **P** ∈ [0, 1]^*M*×*K*^ contains ancestral allele frequencies. We maximize the standard binomial log-likelihood,

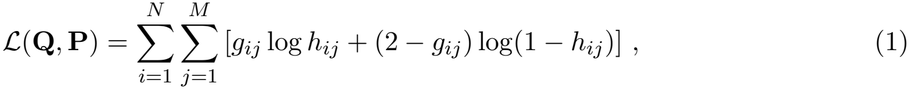

where 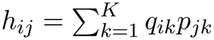 is the individual allele frequency, for individual *i* and SNP *j*, and missing genotypes are excluded from the sum.

Following `fastmixture`, we initialize the model using randomized singular value decomposition (SVD) and ALS on all individuals and up to 50,000 genome-wide SNPs, selected by stratified random sampling. For panels exceeding 50,000 SNPs, we jointly refine the subset estimates using up to 50,000 randomly selected individuals, then refine ancestry proportions for any remaining individuals with the subset allele frequencies held fixed. We initialize allele frequencies at the remaining SNPs by least-squares projection with **Q** fixed, before jointly fitting **Q** and **P** on the full dataset. Both subset refinement and full-data fitting use alternating SQP updates with quasi-Newton acceleration. Memory-mapped genotype access and blockwise processing enable analyses when the genotype dataset exceeds available system RAM, while GPU streaming allows datasets larger than device memory to be processed in blocks. Further details are provided in Supplementary Methods.

## Results

We benchmarked fastmixture2 (v2.2.0) against `ADAMIXTURE` (v1.8.8) [14], `SCOPE` [11], and the original `fastmixture1` (v1.3.0) [10]. Since publication, the default solver in `ADAMIXTURE` changed from `Adam` to `brqn`, and we therefore included both in our benchmarks. All methods were evaluated using the publicly available 1KGP [2] and the synthetic HAPNEST datasets [15]. For each dataset, we randomly sampled 1,000,000 autosomal and diallelic SNPs after applying a minor allele frequency (MAF) threshold of 5%. All methods were run using their default parameters with 32 threads on an AMD EPYC 7543 CPU, while the GPU-based runs were performed on an NVIDIA H100 GPU (80 GB VRAM). For computational feasibility, we limited each run to a maximum runtime of 24 hours and 512 GB of memory. Each method was run using four different random seeds, with the first run serving as a warm-up to mitigate initialization-related overhead. Only the remaining three runs were included in the benchmarking analysis. Moreover, we demonstrate the scalability of fastmixture2 in the All of Us Research Platform [4].

### Scalability across ancestral components

To assess how runtime scales with the number of ancestral components, we ran all methods with *K* = 5 to *K* = 10 on the 1KGP dataset, including 2,504 unrelated individuals across five super-populations. `fastmixture2` had the lowest runtime at every *K* (Figure 1A, and Tables S2 and S4), running on average 9.5× faster than `ADAMIXTURE (Adam)`, 13.7× faster than `ADAMIXTURE (brqn)` and 4.3× faster than `SCOPE` on CPU. On GPU, `fastmixture2` was 5.2× faster than `ADAMIXTURE` (Adam) and 6.5× faster than `ADAMIXTURE (brqn)`. While being the fastest method overall, `fastmixture2` also achieves competitive log-likelihoods across all tested values of *K* on both CPU and GPU (Tables S1 and S3). The corresponding ancestry proportions are visualized in Figures S1–S6.

**Figure 1.**
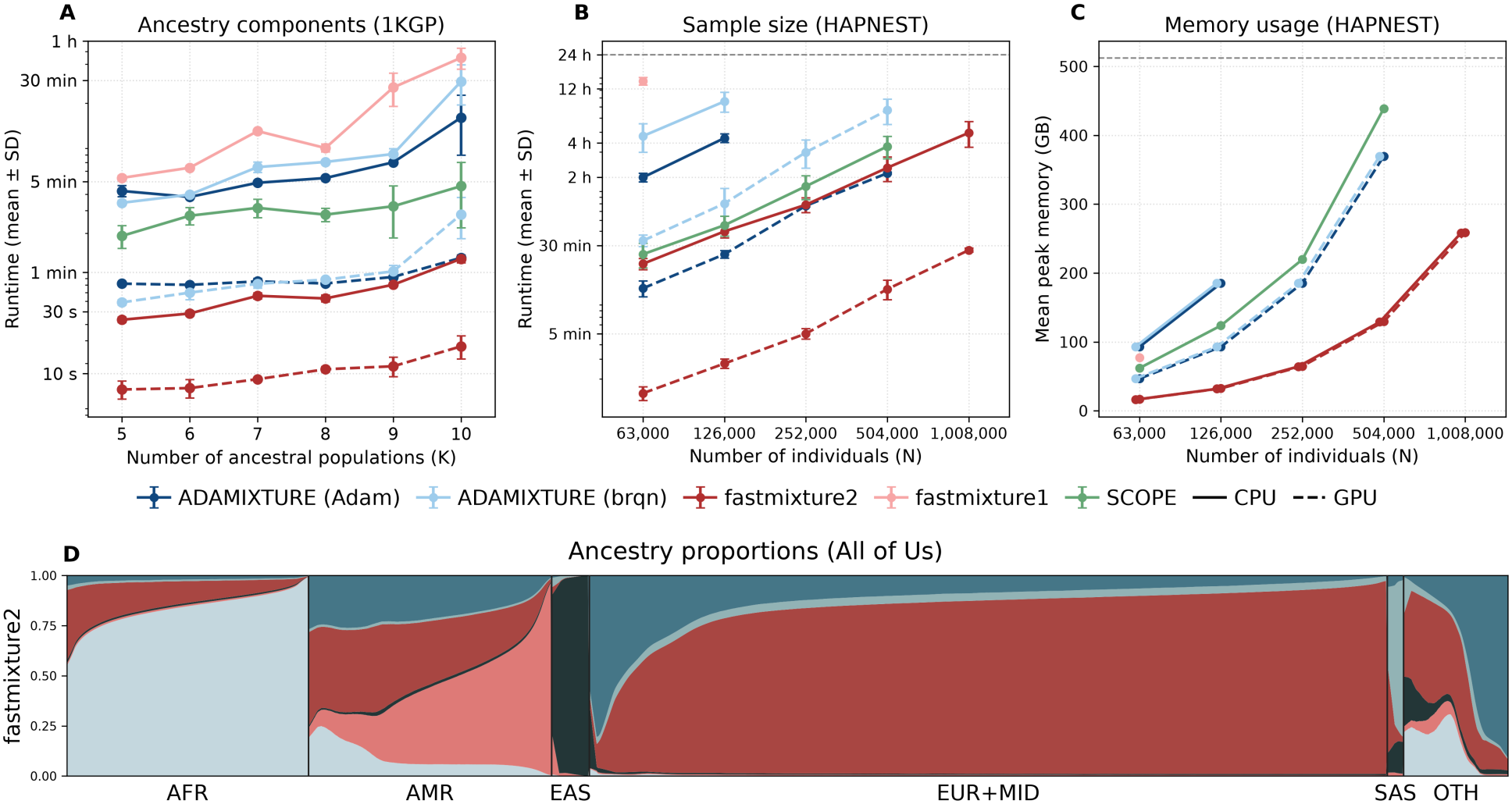
Runtime and memory scalability across methods and datasets using 1,000,000 randomly selected SNPs. Runtime on 1KGP with increasing numbers of ancestral components (A). Runtime (B) and memory use (C) on HAPNEST as the data size increases for *K* = 5. Runtime is shown on a logarithmic scale with mean ± SD, and memory is shown as mean peak usage ± SD across three seeds. Ancestry proportions estimated in All of Us for *K* = 6 (D). To protect individual-level data, each individual’s ancestry proportions are averaged across 20 neighboring individuals within the same grouping, with population labels defined by the All of Us Research Program.

### Scalability across sample size

To evaluate scalability with respect to sample size, we benchmarked runtime and peak memory on the synthetic HAPNEST dataset, which simulated 1,008,000 individuals across six super-populations. We downsampled the dataset within each super-population to create five subsets ranging from 63,000 to 1,008,000 individuals and ran all methods at *K* = 5 (Figure 1B–C). `fastmixture2` was the only method that could process the full dataset on both CPU and GPU, with mean peak memory usage of 258.37 GB and 258.72 GB, respectively. SCOPE scaled up to 504,000 individuals but exceeded the 512 GB memory limit at 1,008,000 individuals (Table S7). On CPU, neither `ADAMIXTURE` method ran beyond 126,000 individuals within the 24-hour time limit (Table S6). The corresponding log-likelihoods and ancestry estimates are provided in Tables S5 and S8 and Figures S7–S8, respectively. On GPU, both methods ran out of memory at 1,008,000 individuals (Table S10).

### Ancestry estimation in All of Us

We further evaluated the scalability of `fastmixture2` using the SNP and indel ACAF threshold callset from the short-read whole-genome sequencing (srWGS) data in the All of Us Research Program. After quality control, the data included 465,702 individuals across six super-populations and an unclassified category (OTH) for individuals who could not be assigned by the All of Us ancestry labeling procedure [4]. Moreover, we randomly sampled 1,000,000 autosomal and diallelic SNPs. At *K* = 6, the estimated ancestry proportions showed substantial variation within the AFR and AMR populations and additional substructure within the combined EUR and MID population (Figure 1D). Ancestry estimates across *K* = 4 to *K* = 6 are visualized in Figure S9.

The run completed in 0.75 h for *K* = 5 (Table S11) using 8 threads on an NVIDIA A100 GPU (40 GB VRAM) on an `a2-highgpu-1g` instance (12 CPU, 6 core, 85 GB memory), corresponding to an estimated compute cost of US$2.76 at the public `us-central1` on-demand rate^1^. As `ADAMIXTURE` would exceed the available memory on the same instance, we projected its cost on a larger GPU instance, a2-ultragpu-4g, under two scenarios. Assuming linear scaling with sample size or preserving the runtime ratio observed on HAPNEST at *K* = 5 yielded estimated costs of US$145.89 (7.20 h) and US$575.56 (28.39 h), respectively (Table S12).

## Discussion

Ancestry estimation is a critical step in genetic studies to control for population stratification, but existing methods have struggled to scale to biobank-sized datasets. Here we present `fastmixture2`, which addresses this limitation by enabling likelihood-based ancestry estimation at biobank scale. We show that `fastmixture2` was the only tested method to process over one million individuals on both CPU and GPU within the benchmark limits, completing analyses that caused the competing methods to either run out of memory or exceed 24-hour time limits. At the same time, `fastmixture2` is the fastest method across all tested values of *K*, running on average 13.7× faster on CPU and 6.5× faster on GPU than the recently proposed `ADAMIXTURE` software (v1.8.8).

Previous All of Us studies estimated ancestry proportions using reference-based approaches [16, 17]. Here, `fastmixture2` jointly estimated ancestry proportions and ancestral allele frequencies across 465,702 participants without predefined reference populations. Completion in less than two hours across multiple *K* values on a single GPU demonstrates the feasibility of this approach in a cloud environment with limited system memory. The resulting components describe variation within the analyzed cohort and depend on the chosen number of components, marker set, and cohort composition.

`fastmixture2` can analyze datasets that exceed available system RAM through memory-mapped genotype access, blockwise CPU processing, and GPU streaming. The peak memory usage observed in our benchmarks therefore does not represent a minimum requirement, although additional disk I/O can increase runtime. This flexibility is particularly valuable in cloud environments, where memory requirements influence both the available instance types and their cost. Together, these advances provide an efficient and flexible framework for ancestry estimation in the biobanks of tomorrow.

## Data and code availability

The fastmixture2 software (v2.2.0) is open-source and freely available at https://github.com/MeisnerLab/fastmixture2. The software release is also available on Zenodo (https://doi.org/10.5281/zenodo.24682952) together with all data needed to reproduce our results in the benchmarking. The synthetic HAPNEST dataset is publicly available at https://www.ebi.ac.uk/biostudies/studies/S-BSST936, and the 1KGP Phase 3 genotype dataset release is publicly available at https://www.internationalgenome.org/home/. This study used data from the All of Us Research Program’s Controlled Tier Dataset v9, available to authorized users on the Researcher Workbench. All participants provided informed consent for participation in the All of Us Research Program.

## Acknowledgments

We gratefully acknowledge All of Us participants for their contributions, without whom this research would not have been possible. We also thank the National Institutes of Health’s [All of Us Research Program](https://allofus.nih.gov/) for making available the participant data and cohort examined in this study.

## Author contributions

J.M. conceptualized the study and implemented the software. L.T. produced all results and visualizations. L.T. and J.M. contributed to writing the manuscript.

## Supplementary Materials

### Supplementary Data

#### 1000 Genomes Project

Phase 3 genotype data from the 1000 Genomes Project (1KGP) [1] were used to evaluate runtime scalability with the number of ancestral components. The dataset includes 2,504 unrelated individuals from 26 populations across five super-populations. We applied a minor allele frequency (MAF) threshold of 5% and randomly downsampled to 1,000,000 autosomal diallelic SNPs. We evaluated runtime and log-likelihood across *K* = 5 to *K* = 10 ancestral components.

#### HAPNEST

The synthetic HAPNEST dataset [2] was used to evaluate runtime and memory scalability with respect to sample size. It simulates common variants for 1,008,000 individuals with known ancestry labels across six ancestry groups. We applied a MAF threshold of 5% and randomly downsampled to 1,000,000 autosomal diallelic SNPs. To evaluate the effect of sample size, we created five subsets by randomly downsampling individuals within each ancestry group, yielding dataset sizes of 63,000, 126,000, 252,000, 504,000, and 1,008,000 individuals. All sample-size comparisons were performed at *K* = 5.

#### All of Us

The All of Us Research Program [3] Controlled Tier Dataset v9 was used to evaluate scalability on real-world biobank data. The data are available to authorized users on the Researcher Workbench. We excluded participants who self-identified as American Indian or Alaska Native, consistent with previous population structure analyses of the All of Us cohort and to avoid research involving Indigenous populations without appropriate ethical and data governance considerations [4].

For the genetic analyses, we used the SNP and indel ACAF threshold callset from the short-read whole-genome sequencing (srWGS) data^2^. This callset retains variants with a population-specific allele frequency > 1% or allele count > 100. Quality control included removing samples flagged by All of Us for technical issues and excluding related individuals (kinship coefficient > 0.1). We additionally applied a MAF threshold of 5% and a per-variant call rate filter of 90%. Finally, we randomly sampled 1,000,000 autosomal diallelic SNPs, resulting in a dataset of 465,702 individuals and 1,000,000 SNPs.

We performed unsupervised ancestry estimation for *K* = 4 to *K* = 6. The genetic ancestry labels supplied by All of Us were used to annotate the results and were not provided as inputs to the unsupervised estimator.

### Supplementary Methods

We describe the initialization and optimization procedures of fastmixture2, using the genotype model defined in the main text. Initialization uses all individuals and up to 50,000 SNPs, whereas subsequent subset refinement can use fewer individuals. The final optimization includes all observed genotypes. Algorithm S1 outlines the procedure for a biobank-scale dataset with more than 50,000 individuals and 50,000 SNPs.

#### Initialization and subset refinement

We initialize **Q** and **P** using randomized singular value decomposition (SVD) and alternating least-squares (ALS), following the original derivation in fastmixture [5]. We perform this step on all individuals and up to 50,000 genome-wide SNPs. When more than 50,000 SNPs are available, we randomly select one SNP from each of 50,000 approximately equal-sized intervals of the ordered variant list. We then jointly refine the subset ancestral allele frequencies and the ancestry proportions of up to 50,000 individuals selected at random without replacement. For any remaining individuals, we refine their initial ancestry estimates with the updated subset allele frequencies held fixed.

We denote the selected SNPs and individuals by *S* and *I*, respectively, and the remaining SNPs and individuals (complement sets) by *S*^*c*^ and *I*^*c*^. Pooled allele frequencies are represented by **f** .

##### Algorithm S1

`fastmixture2` estimation

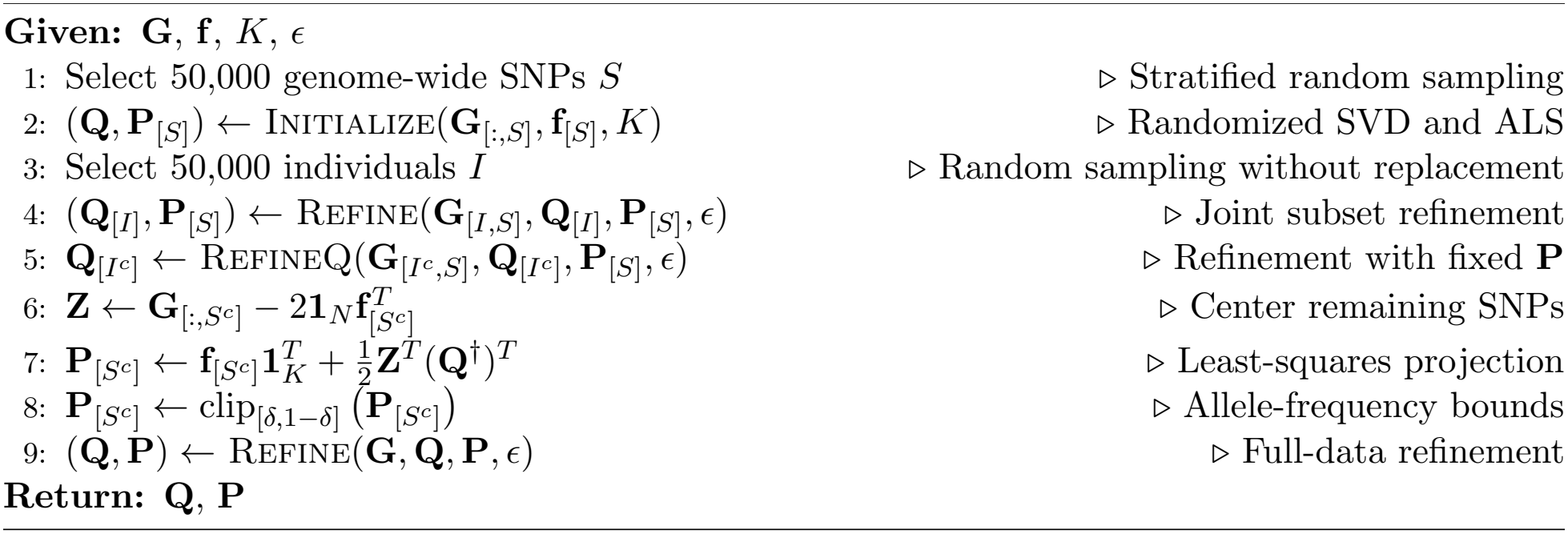

To initialize ancestral allele frequencies at the remaining SNPs, we use least-squares projection with **Q** held fixed, followed by clipping to [*δ*, 1 − *δ*], where *δ* = 10^−5^. Here, **1**_*d*_ denotes a vector of *d* ones and **Q**^†^ is the pseudoinverse. We retain the refined ancestral allele frequencies at the subset SNPs. For smaller datasets, subset refinement uses all individuals when *N* ≤ 50,000. When *M* ≤ 50,000, initialization uses all SNPs and is followed directly by full-data refinement.

#### Likelihood optimization

The Refine routine maximizes the log-likelihood by alternating sequential quadratic programming (SQP) [6] updates of **Q** and **P**. Each sweep updates **Q** first, followed by **P** using the updated ancestry proportions. The RefineQ routine performs the ancestry-proportion updates with **P** fixed.

For a conditional block update, let **x**_*t*_ represent either the ancestry proportions of one individual or the ancestral allele frequencies of one SNP. With the other parameters held fixed, we compute the gradient **g**_*t*_ = ∇_**x**_*L*(**x**_*t*_) and the analytical negative block Hessian 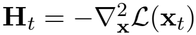 We obtain an SQP proposal by numerically solving the constrained quadratic subproblem:

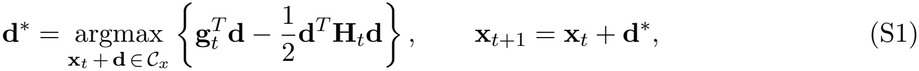

where *C*_*x*_ is the probability simplex for ancestry proportions and [0, 1]^*K*^ for ancestral allele frequencies. After solving the subproblem, we apply numerical clipping and, for ancestry proportions, row normalization. The resulting SQP sweeps are accelerated and evaluated as described below.

#### Quasi-Newton acceleration

We accelerate the SQP updates using the quasi-Newton method of Zhou, Alexander, and Lange (ZAL) [7], using up to three secant conditions, compared to the single secant condition used in `fastmixture` for its expectation-maximization (EM) updates. The quasi-Newton acceleration uses changes between successive estimates to extrapolate the updates. Let ***θ*** contain the parameters in **Q** and **P**, and let *F* denote one alternating SQP sweep. Two successive sweeps give

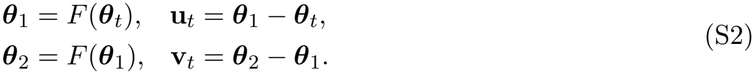

We collect up to three recent pairs of update vectors as columns of **U**_*t*_ and **V**_*t*_. The accelerated estimate is then computed as

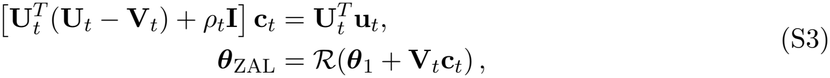

where *ρ*_*t*_ is a small trace-scaled regularization term with multiplier 10^−10^. The operator ℛ clips ancestral allele frequencies and ancestry proportions, then normalizes each row of **Q** to sum to one.

#### Convergence

We evaluate accelerated estimates using the log-likelihood. When acceleration is rejected or gives little or no improvement, we also evaluate the second unaccelerated SQP iterate. During full-data fitting, we additionally check small or non-improving SQP gains using EM with quasi-Newton acceleration (EM/QN). Each EM update computes **Q** and **P** from the same previous estimates. We apply two successive EM updates and calculate a separate scalar acceleration coefficient for each matrix using one secant condition, as in `fastmixture`. Unlike SQP/ZAL, the EM acceleration does not retain a history across iterations.

We terminate full-data optimization when the total accepted improvement in mean log-likelihood per iteration does not exceed the tolerance:

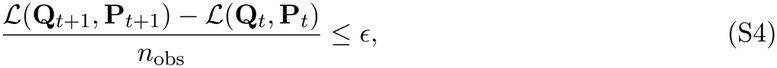

where *n*_obs_ is the number of observed genotypes (*n*_obs_ = *NM* for complete data), and the default is *ϵ* = 10^−10^. This improvement includes any accepted EM/QN update. For subset refinement, we instead proceed to the next stage when SQP/ZAL progress becomes small or non-improving, without the additional EM/QN convergence check.

#### Benchmarking

##### Software versions

- `fastmixture2` v2.2.0
- `fastmixture1` v1.3.0
- `ADAMIXTURE` v1.8.8
- `SCOPE` (no version, commit #e09c6546c67915f87d9aaf2581fbb300ad9c47a3)

##### All of Us cost analysis

We estimated compute costs using the measured `fastmixture2` (v2.2.0) runtime and two hypothetical runtime scenarios for the default BR-QN solver in `ADAMIXTURE` (v1.8.8). The largest HAPNEST GPU benchmark completed by both methods contained *N*_*H*_ = 504,000 individuals, with mean runtimes *T*_*F,H*_ = 12.35 and *T*_*A,H*_ = 467.24 minutes, respectively (Table S9). The All of Us analysis included *N*_*U*_ = 465,702 individuals, where the reported `fastmixture2` run, selected by its highest log-likelihood, required *T*_*F,U*_ = 45.02 minutes (Table S11). Both datasets contained 1,000,000 SNPs and were analyzed at *K* = 5.

The unadjusted scenario assumed linear scaling with sample size:

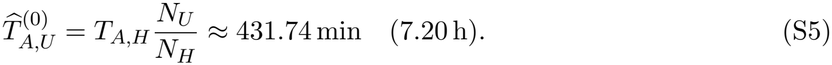

The adjusted scenario preserved the between-method runtime ratio observed on HAPNEST:

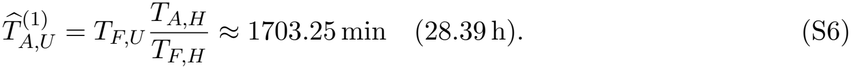

This corresponds to a 3.95× multiplier relative to the unadjusted scenario. It assumes that differences in hardware, cohort characteristics, convergence, and data access affect both methods proportionally. These effects could not be separated. The projections represent hypothetical scenarios rather than uncertainty bounds, as no `ADAMIXTURE` cloud runs were performed.

Costs used public Google Cloud on-demand prices for `us-central1`, accessed on 30 November 2026^3^. For an instance with hourly price *p*_*j*_ in US dollars and a measured or projected runtime *T* in minutes, the estimated compute cost was

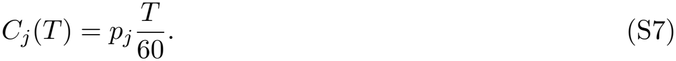

We priced fastmixture2 on its original `a2-highgpu-1g` instance and `ADAMIXTURE` on two illustrative configurations with 680 GB of system RAM (Table S12). These exceed the approximately 342 GB host-memory requirement projected by scaling the HAPNEST measurement in Table S10 by *N*_*U*_ */N*_*H*_ . We did not establish the least expensive feasible configuration. We used the same projected runtimes for both configurations, with no assumed speedup from additional GPUs. Costs cover the entire allocated instance and exclude data preparation, separately billed storage, and idle time. Calculations used the runtimes reported in Tables S9 and S11 and retained full precision until final rounding.

### Supplementary Figures

#### 1000 Genomes Project

**Figure S1:**
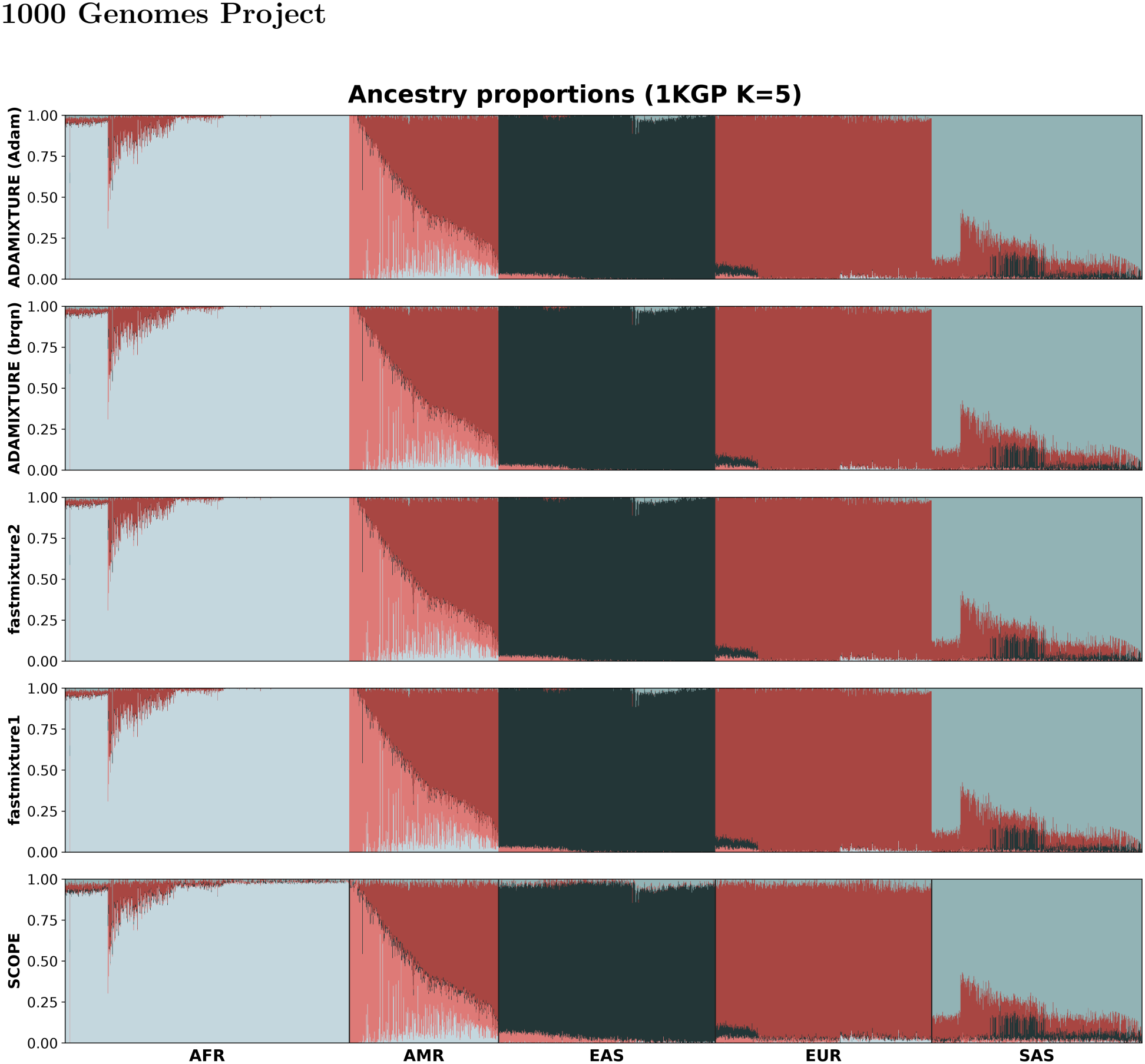
Estimated ancestry proportions for *K* = 5 ancestral components in 1KGP. For each method, the run achieving the highest log-likelihood across three seeds is visualized. Ancestry labels provided in the 1KGP dataset were originally assigned based on geographic origin and participant self-report. Individuals are ordered according to their dominant ancestry component within each ancestry group. Within AFR, LWK, ACB, and ASW are placed first, in that order, followed by individuals who are ordered according to their dominant ancestry component.

**Figure S2:**
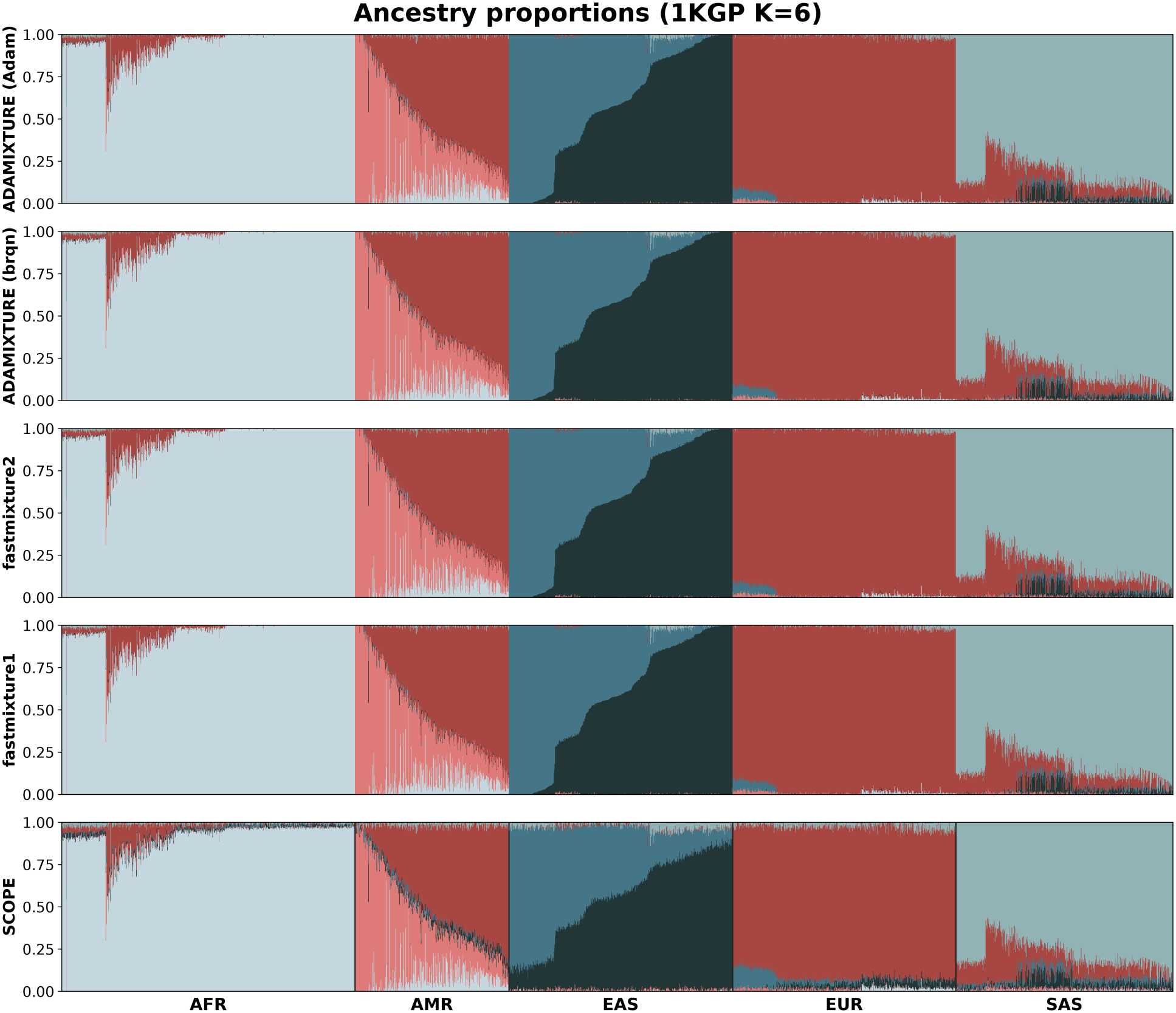
Estimated ancestry proportions for *K* = 6 ancestral components in 1KGP. For each method, the run achieving the highest log-likelihood across three seeds is visualized. Ancestry labels provided in the 1KGP dataset were originally assigned based on geographic origin and participant self-report. Individuals are ordered according to their dominant ancestry component within each ancestry group. Within AFR, LWK, ACB, and ASW are placed first, in that order, followed by individuals who are ordered according to their dominant ancestry component.

**Figure S3:**
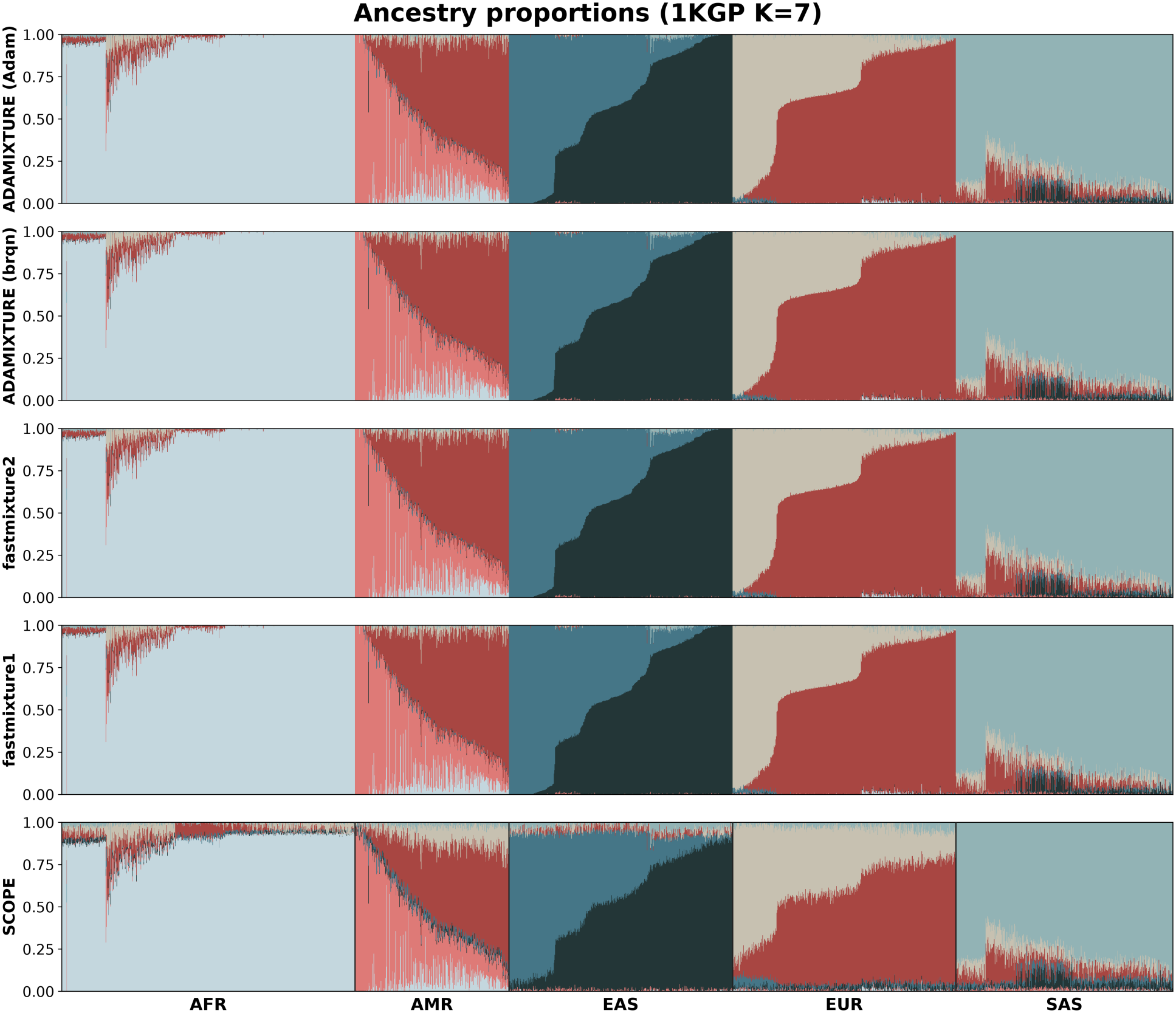
Estimated ancestry proportions for *K* = 7 ancestral components in 1KGP. For each method, the run achieving the highest log-likelihood across three seeds is visualized. Ancestry labels provided in the 1KGP dataset were originally assigned based on geographic origin and participant self-report. Individuals are ordered according to their dominant ancestry component within each ancestry group. Within AFR, LWK, ACB, and ASW are placed first, in that order, followed by individuals who are ordered according to their dominant ancestry component.

**Figure S4:**
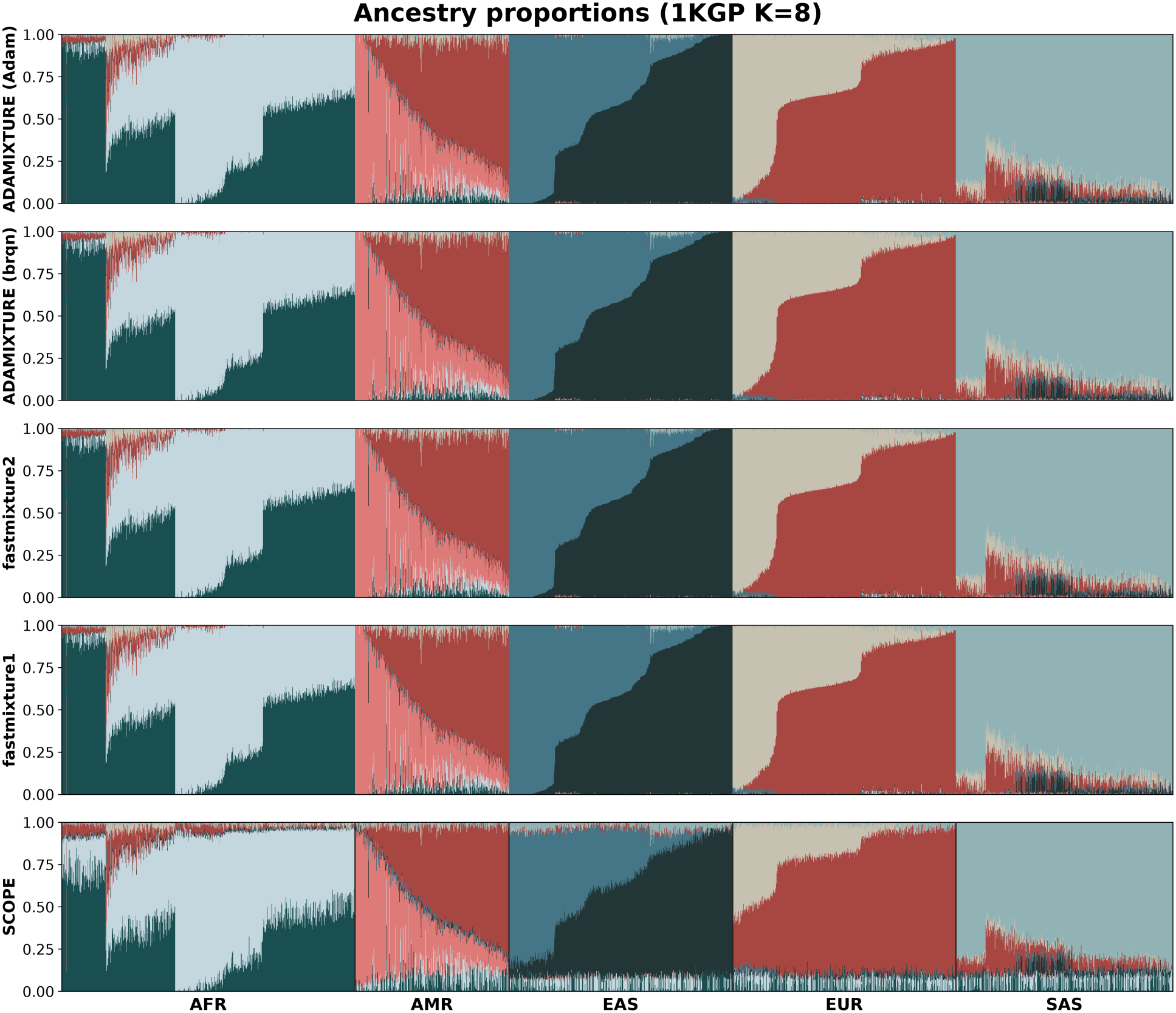
Estimated ancestry proportions for *K* = 8 ancestral components in 1KGP. For each method, the run achieving the highest log-likelihood across three seeds is visualized. Ancestry labels provided in the 1KGP dataset were originally assigned based on geographic origin and participant self-report. Individuals are ordered according to their dominant ancestry component within each ancestry group. Within AFR, LWK, ACB, and ASW are placed first, in that order, followed by individuals who are ordered according to their dominant ancestry component.

**Figure S5:**
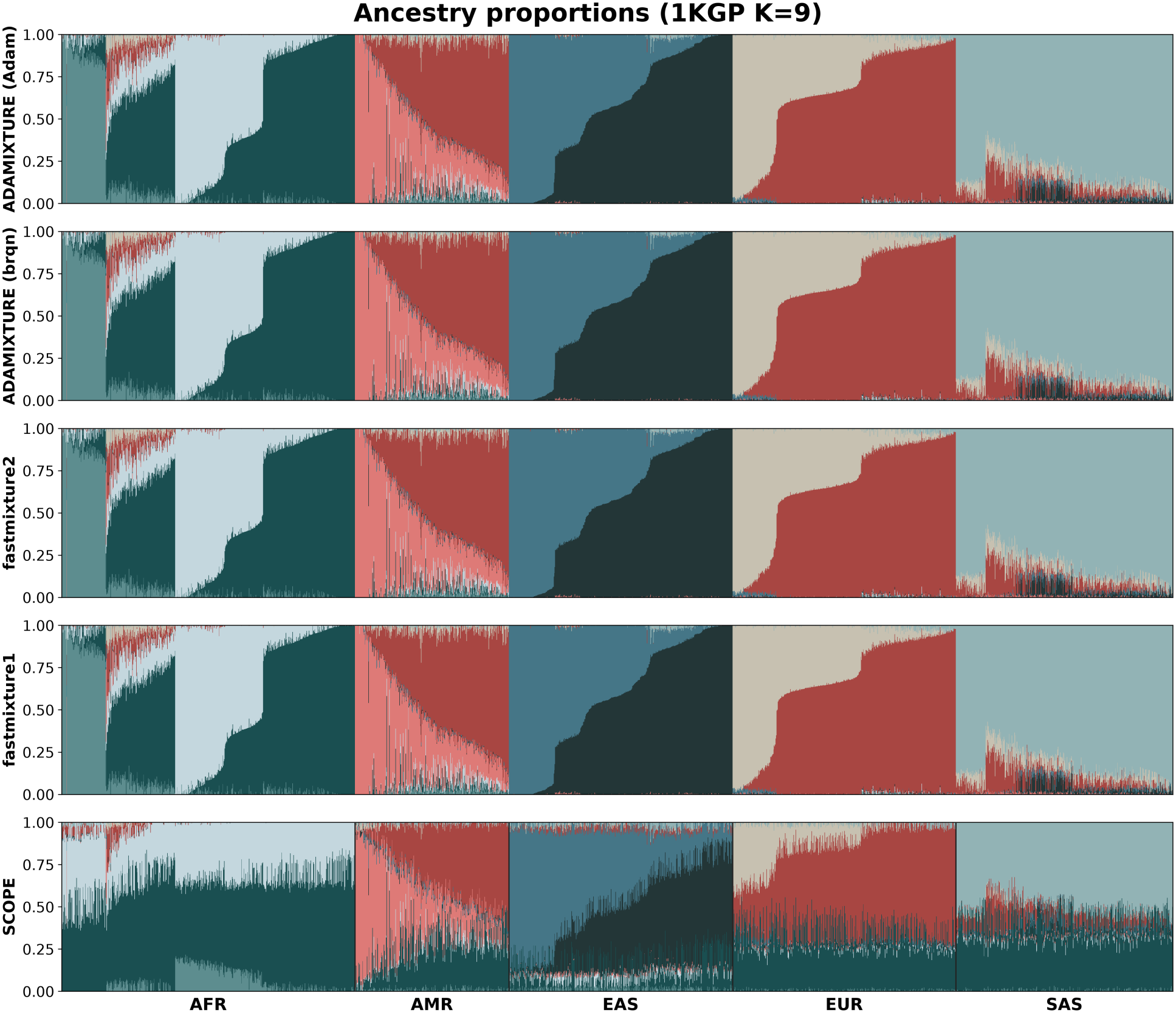
Estimated ancestry proportions for *K* = 9 ancestral components in 1KGP. For each method, the run achieving the highest log-likelihood across three seeds is visualized. Ancestry labels provided in the 1KGP dataset were originally assigned based on geographic origin and participant self-report. Individuals are ordered according to their dominant ancestry component within each ancestry group. Within AFR, LWK, ACB, and ASW are placed first, in that order, followed by individuals who are ordered according to their dominant ancestry component.

**Figure S6:**
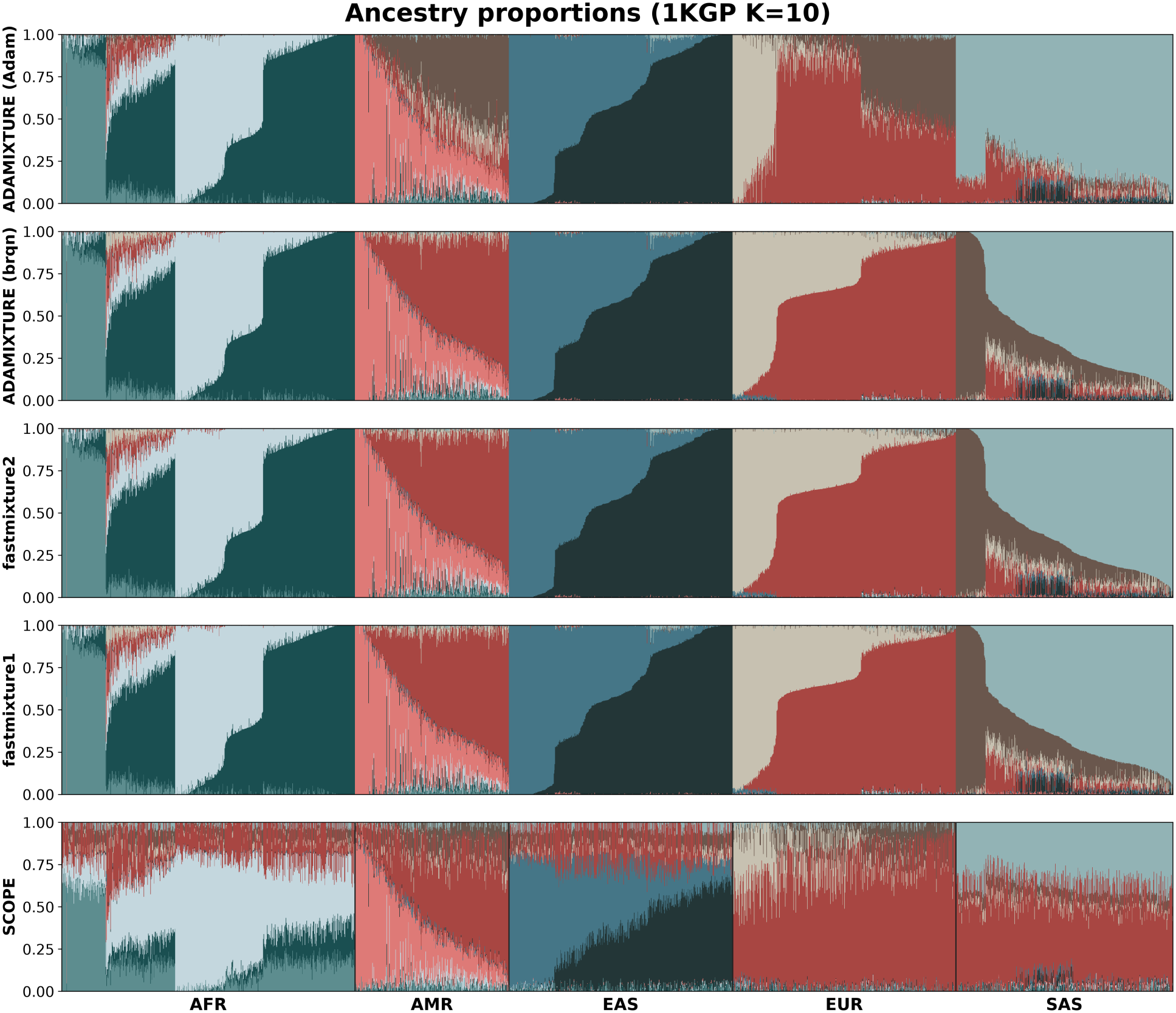
Estimated ancestry proportions for *K* = 10 ancestral components in 1KGP. For each method, the run achieving the highest log-likelihood across three seeds is visualized. Ancestry labels provided in the 1KGP dataset were originally assigned based on geographic origin and participant self-report. Individuals are ordered according to their dominant ancestry component within each ancestry group. Within AFR, LWK, ACB, and ASW are placed first, in that order, followed by individuals who are ordered according to their dominant ancestry component.

#### HAPNEST

**Figure S7:**
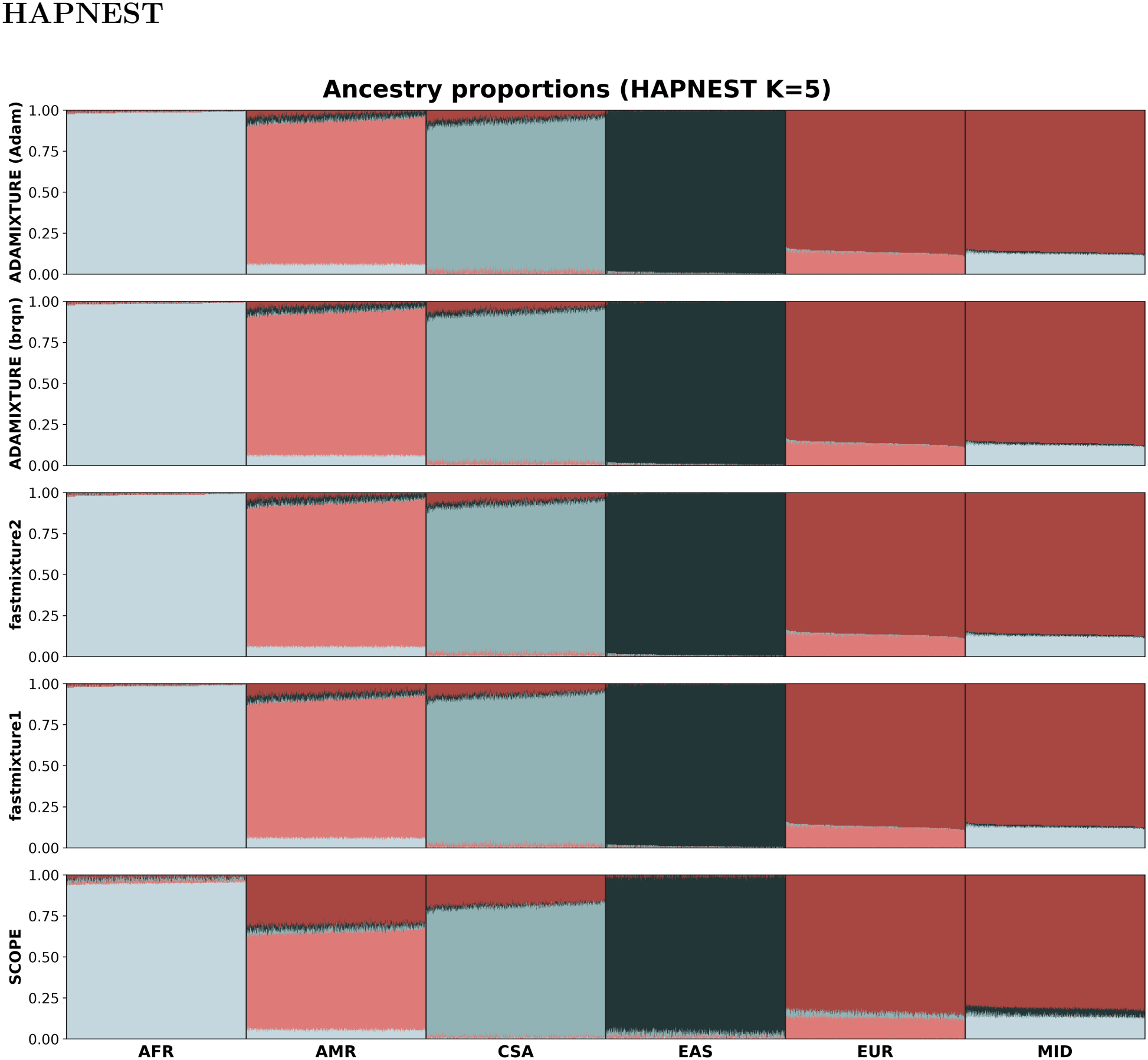
Estimated ancestry proportions for *K* = 5 ancestral components across 63,000 individuals in the HAPNEST dataset. For each method, the run achieving the highest log-likelihood across three seeds is visualized. Ancestry labels are based on reference panels from the 1000 Genomes Project (1KGP) and the Human Genome Diversity Project (HGDP), following the gnomAD/1KGP/HGDP super-population classification.

**Figure S8:**
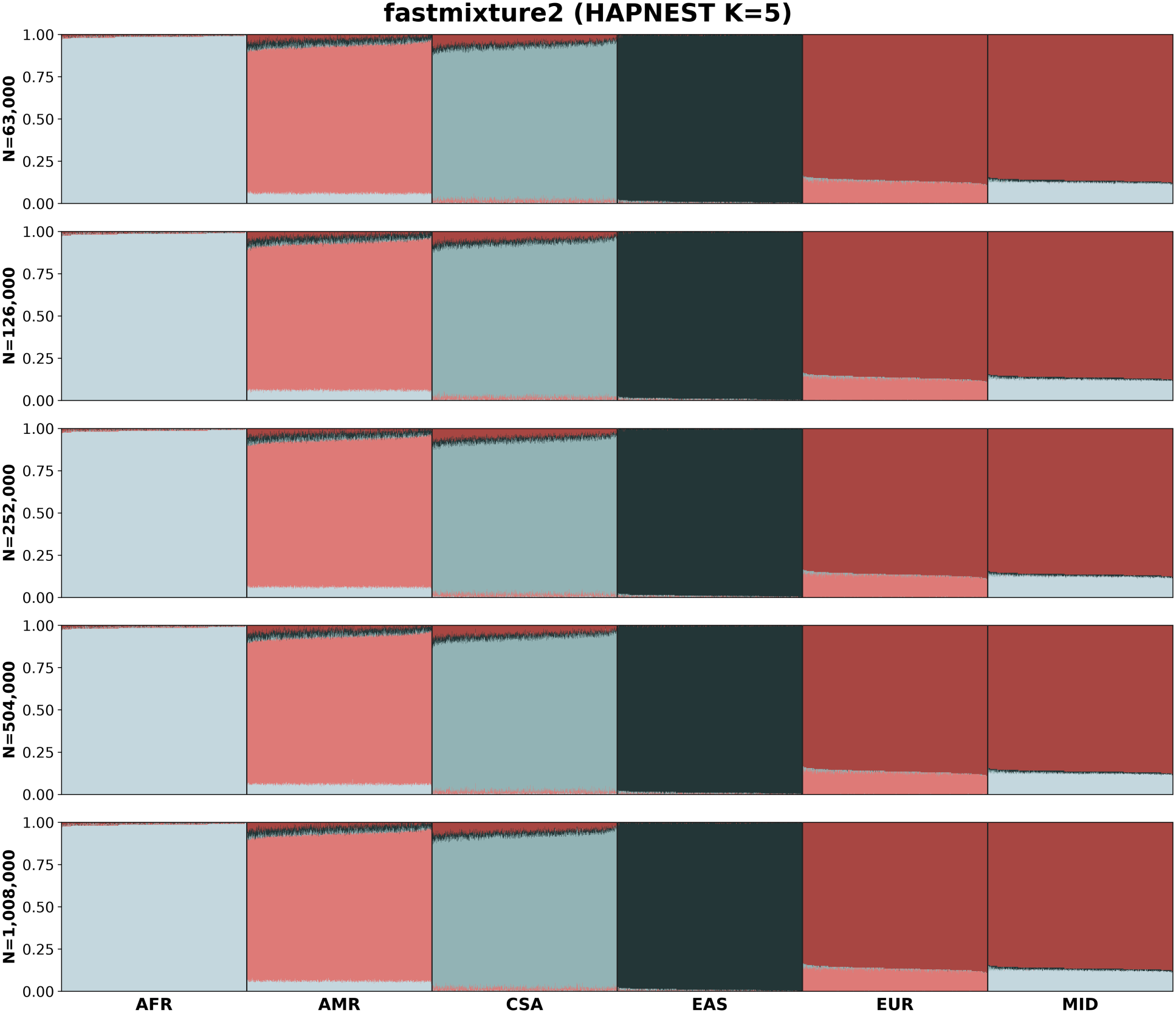
Estimated ancestry proportions for *K* = 5 ancestral components across increasing HAPNEST dataset sizes, ranging from 63,000 to 1,008,000 individuals. `fastmixture2` was the only method able to scale to the full dataset and is therefore the only method shown. For each dataset, the run achieving the highest log-likelihood across three seeds is visualized. Ancestry labels are based on reference panels from the 1KGP and the Human Genome Diversity Project (HGDP), following the gnomAD/1KGP/HGDP super-population classification.

#### All of Us

**Figure S9:**
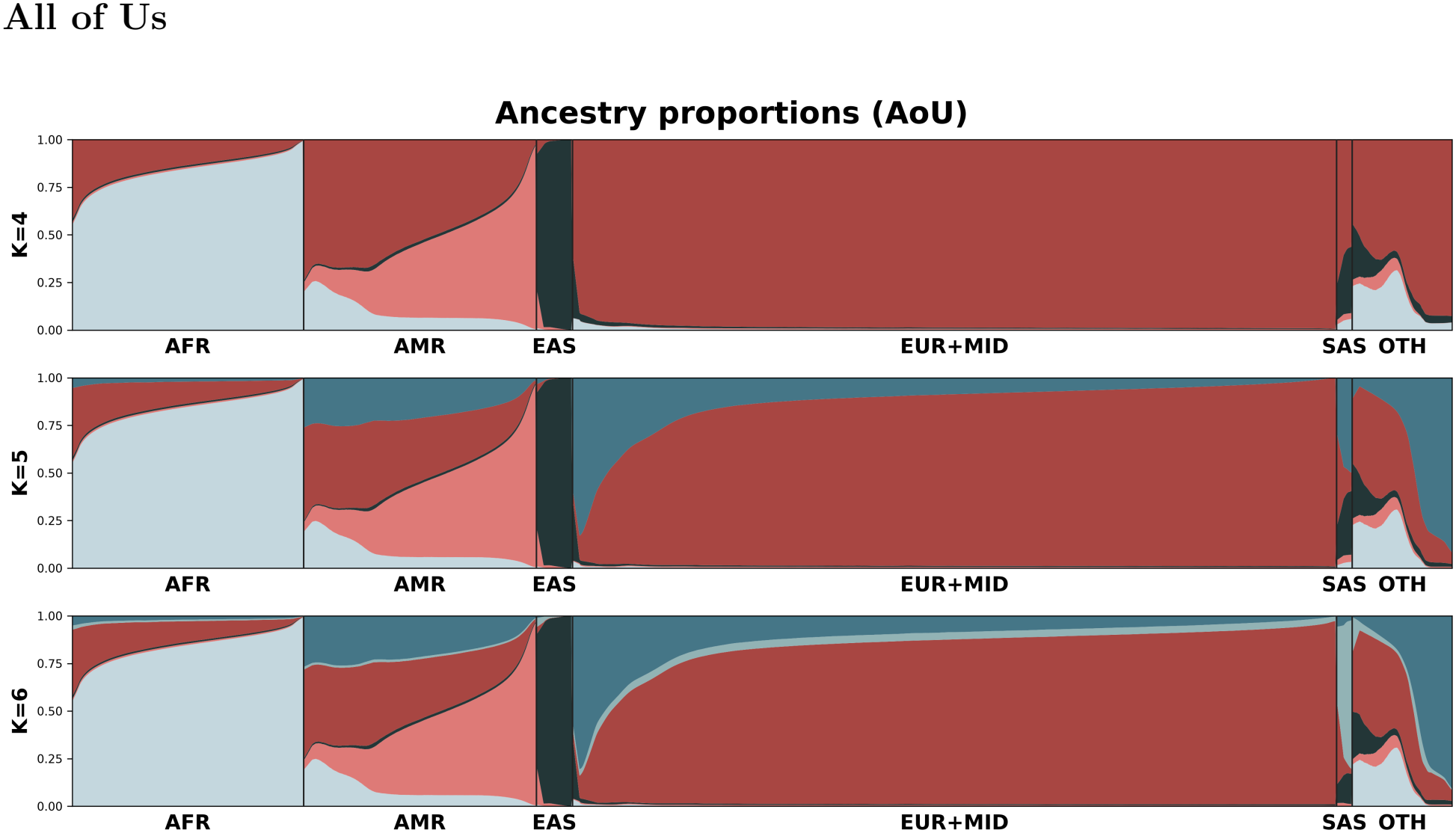
Estimated ancestry proportions for *K* = 4 to *K* = 6 ancestral components in All of Us. `fastmixture2` was the only model evaluated due to runtime, memory and computational cost constraints. Ancestry labels provided by the All of Us Research Program were inferred by projecting participants onto a PCA space constructed using reference samples from the 1000 Genomes Project (1KGP) and the Human Genome Diversity Project, followed by classification using a random forest model. Individuals are ordered according to their dominant ancestry component within each ancestry group. For visualization, each individual’s ancestry proportions are averaged across 20 neighboring individuals within the same ancestry group.

### Supplementary Tables

#### 1000 Genomes Project

**Table S1:** Mean log-likelihood for *K* = 5 to *K* = 10 using 1KGP data on CPU. All methods were run with three seeds, and results were averaged across the three runs, with standard deviations (SD) in parentheses.

| *K* | ADAMIXTURE (Adam) | ADAMIXTURE (brqn) | fastmixture2 | fastmixture1 | SCOPE |
|---|---|---|---|---|---|
| 5 | -2199431731.85 (0.384) | **-2199431729.98 (0.016)** | -2199431730.25 (0.023) | -2199431733.20 (0.300) | -2200126924.75 (679.371) |
| 6 | -2197076561.28 (0.010) | **-2197076559.63 (0.013)** | -2197076560.05 (0.008) | -2197076570.80 (4.803) | -2198160529.06 (1056.379) |
| 7 | -2195417770.28 (332868.462) | -2195417768.62 (332868.583) | **-2195099043.98 (0.045)** | -2195099091.90 (5.992) | -2196917438.47 (919.317) |
| 8 | -2193414197.71 (0.130) | **-2193414196.21 (0.007)** | -2193414196.94 (0.040) | -2193414249.47 (35.502) | -2201327323.92 (9256.005) |
| 9 | -2192005993.15 (0.047) | **-2192005991.12 (0.036)** | -2192005992.47 (0.116) | -2192109712.17 (179608.848) | -2229042000.70 (8202089.261) |
| 10 | -2191042132.76 (15.914) | -2190997820.47 (76733.675) | **-2190909217.37 (0.152)** | -2190909313.23 (24.721) | -2215507725.42 (14613029.341) |

**Table S2:** Mean runtime in minutes for *K* = 5 to *K* = 10 using 1KGP data on CPU. All methods were run with three seeds, and results were averaged across the three runs, with standard deviations (SD) in parentheses.

| *K* | ADAMIXTURE (Adam) | ADAMIXTURE (brqn) | fastmixture2 | fastmixture1 | SCOPE |
|---|---|---|---|---|---|
| 5 | 4.23 (0.417) | 3.43 (0.141) | **0.43 (0.021)** | 5.33 (0.245) | 1.91 (0.382) |
| 6 | 3.80 (0.113) | 3.96 (0.134) | **0.48 (0.022)** | 6.38 (0.253) | 2.73 (0.419) |
| 7 | 4.89 (0.140) | 6.45 (0.581) | **0.66 (0.035)** | 12.20 (0.250) | 3.14 (0.501) |
| 8 | 5.32 (0.084) | 7.07 (0.197) | **0.63 (0.037)** | 9.04 (0.637) | 2.78 (0.331) |
| 9 | 7.02 (0.289) | 8.13 (0.821) | **0.80 (0.018)** | 26.43 (7.554) | 3.23 (1.383) |
| 10 | 15.50 (7.525) | 29.40 (10.072) | **1.27 (0.090)** | 44.71 (8.283) | 4.61 (2.411) |

**Table S3:** Mean log-likelihood for *K* = 5 to *K* = 10 using 1KGP data on GPU. All methods were run with three seeds, and results were averaged across the three runs, with standard deviations (SD) in parentheses.

| *K* | ADAMIXTURE (Adam) | ADAMIXTURE (brqn) | fastmixture2 |
|---|---|---|---|
| 5 | -2199431731.49 (0.128) | **-2199431729.97 (0.006)** | -2199431730.22 (0.033) |
| 6 | -2197200424.24 (214537.112) | -2197200422.67 (214537.074) | **-2197076560.03 (0.048)** |
| 7 | -2195293741.14 (168611.862) | -2195293739.71 (168611.977) | **-2195099043.93 (0.008)** |
| 8 | -2193414197.48 (0.010) | **-2193414196.30 (0.107)** | -2193414196.91 (0.019) |
| 9 | -2192005992.72 (0.393) | **-2192005991.09 (0.041)** | -2192005992.41 (0.048) |
| 10 | -2190997836.64 (76746.737) | -2190953518.04 (76732.775) | **-2190909217.55 (0.076)** |

**Table S4:** Mean runtime in minutes on 1KGP across three seeds on GPU, with standard deviations (SD) in parentheses.

| *K* | ADAMIXTURE (Adam) | ADAMIXTURE (brqn) | fastmixture2 |
|---|---|---|---|
| 5 | 0.82 (0.010) | 0.59 (0.030) | **0.13 (0.020)** |
| 6 | 0.80 (0.026) | 0.70 (0.083) | **0.13 (0.021)** |
| 7 | 0.85 (0.047) | 0.82 (0.061) | **0.15 (0.005)** |
| 8 | 0.82 (0.010) | 0.88 (0.031) | **0.18 (0.008)** |
| 9 | 0.92 (0.049) | 1.02 (0.111) | **0.19 (0.032)** |
| 10 | 1.30 (0.048) | 2.79 (0.974) | **0.27 (0.054)** |

#### HAPNEST

**Table S5:** Mean log-likelihood across increasing HAPNEST sample size (*N*) on CPU. All methods were run with three seeds, and results were averaged across the three runs, with standard deviations (SD) in parentheses.

| *N* | ADAMIXTURE (Adam) | ADAMIXTURE (brqn) | fastmixture2 | fastmixture1 | SCOPE |
|---|---|---|---|---|---|
| 63,000 | -54785811147.12 (186.24) | **-54785810888.72 (6.19)** | -54785810977.62 (76.91) | -54785822374.30 (1116.91) | -54798656898.79 (143282.11) |
| 126,000 | -109574175257.68 (283.74) | **-109574174873.97 (7.42)** | -109574175014.68 (72.39) | - | -109599817994.03 (275036.31) |
| 252,000 | - | - | **-219152079066.28 (454.04)** | - | -219203340202.85 (583512.30) |
| 504,000 | - | - | **-438308187803.04 (1113.04)** | - | -438410675230.97 (1193828.82) |
| 1,008,000 | - | - | **-876617206123.79 (1506.26)** | - | - |

**Table S6:** Mean runtime in minutes across increasing HAPNEST sample size (*N*) on CPU. All methods were run with three seeds, and results were averaged across the three runs, with standard deviations (SD) in parentheses.

| *N* | ADAMIXTURE (Adam) | ADAMIXTURE (brqn) | fastmixture2 | fastmixture1 | SCOPE |
|---|---|---|---|---|---|
| 63,000 | 119.44 (10.82) | 276.44 (78.04) | **20.68 (2.39)** | 842.51 (64.87) | 25.12 (6.07) |
| 126,000 | 265.39 (23.08) | 558.42 (111.38) | **39.91 (5.09)** | - | 45.23 (8.93) |
| 252,000 | - | - | **68.55 (10.02)** | - | 99.69 (23.95) |
| 504,000 | - | - | **145.20 (35.72)** | - | 224.02 (49.37) |
| 1,008,000 | - | - | **295.19 (75.62)** | - | - |

**Table S7:**
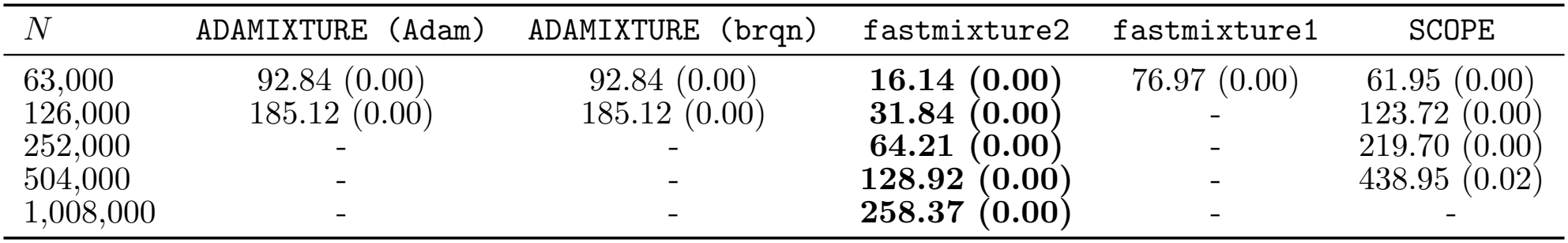
Mean peak memory in GB across increasing HAPNEST sample size (*N*) on CPU. All methods were run with three seeds, and results were averaged across the three runs.

**Table S8:** Mean log-likelihood across increasing HAPNEST sample size (*N*) on GPU. All methods were run with three seeds, and results were averaged across the three runs, with standard deviations (SD) in parentheses.

| *N* | ADAMIXTURE (Adam) | ADAMIXTURE (brqn) | fastmixture2 |
|---|---|---|---|
| 63,000 | -54785811338.39 (282.13) | **-54785810892.68 (7.57)** | -54785810987.22 (68.77) |
| 126,000 | -109574175243.30 (339.13) | **-109574174875.51 (11.40)** | -109574175054.97 (179.95) |
| 252,000 | -219152079443.87 (567.65) | **-219152078559.89 (11.29)** | -219152078953.77 (294.13) |
| 504,000 | -438308189034.34 (285.88) | **-438308186724.72 (8.00)** | -438308187673.29 (925.27) |
| 1,008,000 | - | - | **-876617205396.77 (821.93)** |

**Table S9:** Mean runtime in minutes across increasing HAPNEST sample size (*N*) on GPU. All methods were run with three seeds, and results were averaged across the three runs, with standard deviations (SD) in parentheses.

| *N* | ADAMIXTURE (Adam) | ADAMIXTURE (brqn) | fastmixture2 |
|---|---|---|---|
| 63,000 | 12.57 (1.98) | 33.06 (3.87) | **1.49 (0.21)** |
| 126,000 | 25.10 (1.93) | 70.28 (25.44) | **2.73 (0.26)** |
| 252,000 | 67.09 (1.69) | 198.93 (55.25) | **5.01 (0.54)** |
| 504,000 | 130.08 (2.61) | 467.24 (116.61) | **12.35 (2.40)** |
| 1,008,000 | - | - | **27.28 (1.08)** |

**Table S10:** Mean peak memory in GB across increasing HAPNEST sample size (*N*) on GPU. All methods were run with three seeds, and results were averaged across the three runs.

| *N* | ADAMIXTURE (Adam) | ADAMIXTURE (brqn) | fastmixture2 |
|---|---|---|---|
| 63,000 | 46.71 (0.00) | 46.71 (0.00) | **16.79 (0.00)** |
| 126,000 | 92.85 (0.00) | 92.85 (0.00) | **32.46 (0.00)** |
| 252,000 | 185.14 (0.00) | 185.14 (0.00) | **64.78 (0.00)** |
| 504,000 | 369.70 (0.00) | 369.70 (0.00) | **129.44 (0.01)** |
| 1,008,000 | - | - | **258.72 (0.00)** |

#### All of Us

**Table S11:** fastmixture2 results on All of Us for *K* = 4 to *K* = 6. For each *K*, the runtime in minutes and log-likelihood are reported for the seed with the highest log-likelihood. Please note that runtime can be highly affected by cloud instance traffic.

| *K* | Runtime | Log-likelihood |
|---|---|---|
| 4 | 40.13 | −430858282728.23 |
| 5 | 45.02 | −430490442546.81 |
| 6 | 93.15 | −430315378417.14 |

**Table S12:** Estimated compute costs for the All of Us analysis at *K* = 5. The `fastmixture2` runtime was measured. For `ADAMIXTURE` (brqn), unadjusted projections use linear sample-size scaling, while adjusted projections preserve the between-method runtime ratio observed on HAPNEST. Costs use public us-central1 on-demand prices accessed on 30 November 2026 and cover the entire allocated instance. Hourly prices, runtimes, and costs are rounded for display.

| Method | Instance | Scenario | Price (US\$/h) | Runtime (h) | Cost (US\$) |
|---|---|---|---|---|---|
| fastmixture2 | a2-highgpu-1g | Observed | 3.67339 | 0.75 | 2.76 |
| ADAMIXTURE (brqn) | a2-ultragpu-4g | Unadjusted | 20.27519 | 7.20 | 145.89 |
| ADAMIXTURE (brqn) | a2-ultragpu-4g | Adjusted | 20.27519 | 28.39 | 575.56 |
| ADAMIXTURE (brqn) | a2-highgpu-8g | Unadjusted | 29.38708 | 7.20 | 211.46 |
| ADAMIXTURE (brqn) | a2-highgpu-8g | Adjusted | 29.38708 | 28.39 | 834.23 |

## Footnotes

1 https://cloud.google.com/products/compute/pricing/accelerator-optimized, accessed 30 November 2026

2 ACAF threshold callset documentation, accessed 30 November 2026

3 https://cloud.google.com/products/compute/pricing/accelerator-optimized

